# MuscleMimic-Exo: Full-Body Musculoskeletal Simulation of Exoskeleton-Assisted Dynamic Walking

**DOI:** 10.64898/2026.11.30.770390

**Authors:** Huiyi Wang, Rishabh Rastogi, József Kövecses, Seungmoon Song, Guillaume Durandau

## Abstract

Physical human–device interaction is central to neurorehabilitation and assistive robotics, yet simulation-based research often relies on simplified musculoskeletal models. Here, we integrate MyoAssist and MuscleMimic to enable full-body, muscle-driven simulation of human–exoskeleton interactions using experimental reference motions. Using a model with 354 muscle actuators, we evaluate three Dephy ExoBoot controllers during dynamic walking. The simulation accurately reproduces experimental exoskeleton torque profiles during steady walking (*r* = 0.99 ± 0.01) and speed transitions (*r* = 0.96 ± 0.05), while also capturing key gait kinematics, kinetics, and reductions in selected muscle activations under assistance. During speed changes, it also captures experimentally observed opposition between exoskeleton torque and biological ankle moment, although predicted metabolic changes remain smaller than experimental measurements. However, simulated ankle kinematics primarily follow the reference motion rather than independently adapting to assistance, suggesting that higher-level control objectives are needed to capture spontaneous gait adaptations. Together, our study enables experimental validation of muscle-driven human–exoskeleton simulation, demonstrating strong agreement in exoskeleton control and gait biomechanics, while revealing limitations in predicting muscle-level responses and spontaneous gait adaptations.

## I. Introduction

Lower-limb exoskeletons have emerged as a promising technology for gait assistance. During the gait cycle, these devices can provide torque in parallel with the user’s joints to improve walking mobility. A primary design goal for powered exoskeletons and exosuits is to reduce the metabolic cost of walking [1], [2] by providing torque assistance to key joints and offloading muscle groups. Those research allow advancements for both augmenting human performance and assisting the disabled [3]. Beyond augmentation in able-bodied individuals, these devices hold significant promise for individuals with motor impairments where they can facilitate rehabilitation and improve functional walking capacity [4].

However, designing effective exoskeletons has proven to be a challenging problem, as the efficacy of these devices is strongly dependent on the timing and magnitude of the delivered assistance [1]. Human-in-the-loop optimization personalizes assistance directly to the wearer and can significantly reduce metabolic cost of walking, but requires substantial per-user experimental time and specialized instrumentation to perform exhaustive search iterations across parameter conditions, making it time-consuming, labor-intensive, and physically demanding [5], [6], [7].

Meanwhile, learning in simulation offers a pathway to expose exoskeleton controllers to a substantially wide range of conditions prior to deployment. Simulation-based approaches have proven useful both for the analysis of exoskeleton-assisted locomotion [8] and the design of exoskeleton controllers [9]. Moreover, recent advancements in musculoskeletal (MSK) simulation [10], [11] allow those exoskeleton controllers to be tested beyond simplified torque-driven models [12] which showed that replacing muscles with joint torque actuators changed the predicted response to exoskeleton torques [13]. Those MSK simulation studies, when compared with experimental indirect calorimetry, have reproduced relative metabolic-cost trends in some walking and exosuit conditions [14].

Recent studies have attempted to combine exoskeleton control in coupled MSK simulation. For example, Muscle-synergy priors and policy distillation have transferred speed- and slope-adaptive hip assistance to hardware [15], improve gait asymmetry with ankle exoskeleton assistance [16], and human-aligned simulation has optimized hip-assistance parameters without human trials [9]. Nevertheless, these studies mainly assess whether a controller works in simulation or transfers to hardware. Fewer studies have tested whether simulation reproduces the experimentally measured differences between controllers in device behavior and human response across walking conditions with the exception of [17] for two resistive knee-skeletons but with simplied saggital plane MSK model. Across all these advances, the replicability of the effect of different controllers on the MSK system is seldom treated as an explicit validation problem. Understanding this would not only help us identify and iterate on the optimal exoskeleton control stratgies, but might even help us understand the underlying gap between the current MSK model and the actual human replication to resolve the discrepancies between simulated and measured metabolic savings and muscle responses [18].

Hence, we integrate MyoAssist [19] ankle-exoskeleton models and controllers with MuscleMimic [20], a scalable framework for muscle-actuated full-body motion imitation. Using experimental data across zero-torque (ZT), phase-based control (PBC), Machine learning - phase-based control (ML-PBC), and virtual neuromuscular controller (VNMC) conditions, we ask the question: *To what extent can MuscleMimic predict human–exoskeleton interactions, both in terms of exoskeleton control behavior and physiological responses?* Our results show that the simulation can:

1. Reproduces the distinct assistance phase shift (APS) responses of the three controllers during speed transitions, with a median Pearson correlation of 0.96 between simulated and experimental torque profiles.
2. Captures experimental gait kinematics and kinetics during steady walking, alongside controller-dependent changes in simulated lower-limb muscle activations.
3. Reproduces the opposition between biological ankle moment and exoskeleton torque during speed transitions with PBC.
4. Reveals that simulated gait kinematics primarily follow reference motions rather than independently adapting to exoskeleton assistance.

Together, our study establishes an experimental validation of muscle-driven human–exoskeleton simulation, identifying both its capabilities in reproducing mechanical interactions and its limitations in predicting physiological adaptation.

## II. Methdology

### A. Simulation

Our simulation uses MyoFullbody [21], [20], which includes the pelvis, trunk, bilateral arms, and legs with 82 joints, and 354 tendon-driven muscle actuators. The muscles are modeled as Hill-type muscles with no pennation angle nor elasticity for faster computation following MuJoCo [22]. The bilateral Dephy ExoBoot model is taken from [19] that has its meshes attached to the pelvis, shanks, and feet, retaining its modeled mass, inertia, geometry, and foot contacts (Figure 1c). Each side has a direct ankle-joint torque actuator driven independently of the muscle policy. These actuators are ideal torque sources with fixed gain and command limits and do not model electromechanical motor dynamics.

**Fig. 1.**
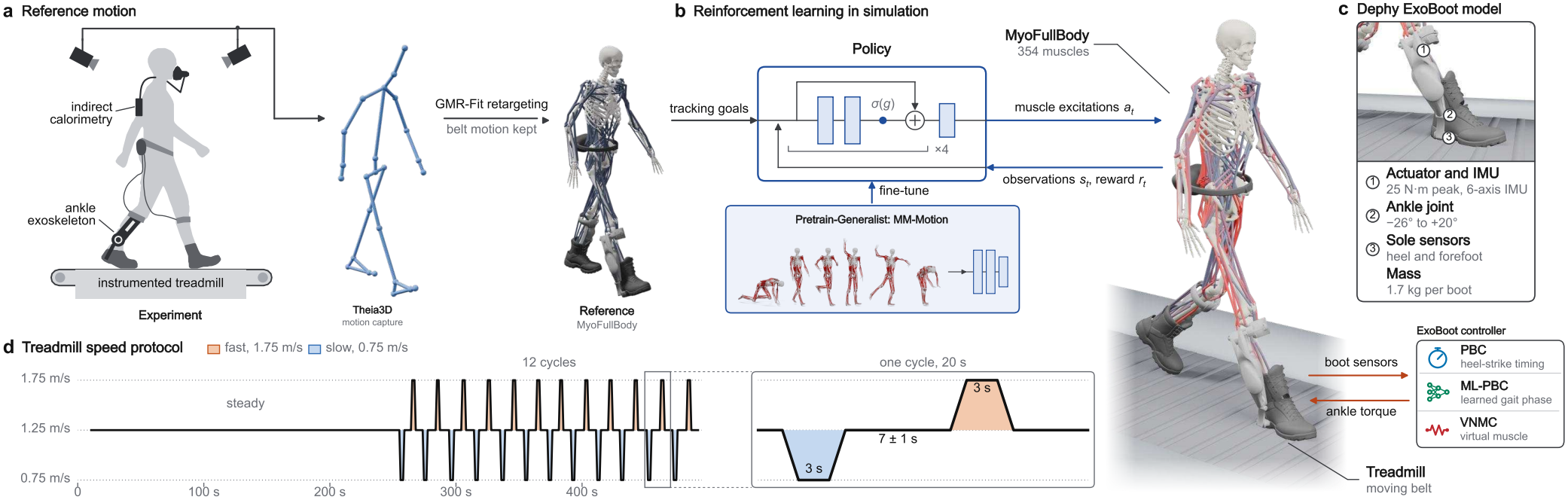
Full-body muscle-driven simulation of human walking with the Dephy ExoBoot. **(a)** Reference motion collection. Theia3D motion capture data from human experiments are retargeted to MyoFullBody using GMR-Fit, preserving treadmill belt motion. **(b)** Reinforcement learning framework. A PPO-trained policy tracks reference motions through muscle excitations, while the ExoBoot controller independently applies ankle torque using simulated sensor feedback. We examine three control modes of the exoskeleton: phase-based control (PBC), Machine-Learning phase-based control (ML-PBC), and virtual neuromuscular controller (VNMC). **(c)** Dephy ExoBoot model integrated with MyoFullBody, retaining device mass, geometry, joint limits, and sensors. **(d)** Treadmill speed protocol. Each trial begins with steady walking, followed by repeated acceleration and deceleration cycles with randomized intervals between speed changes (7 ± 1 s).

### B. Data Collection and Processing

The split-belt, instrumented treadmill walking dataset was collected from 11 participants at Northeastern University with an average age of 25.6 ± 4.3 years old, height of 1.69 ± 0.06 m and weight of 77.8 ± 16.3 kg (Figure 1a). The dataset was recorded using Theia3D markerless motion capture, with segment poses recorded in C3D format. Each eight-minute trial comprised four minutes of steady walking at 1.25 m/s, followed by four minutes of repeated speed transitions between 0.75, 1.25, and 1.75 m/s (Figure 1d). We define four transition types: acceleration onset from 1.25 to 1.75 m/s, acceleration return from 1.75 to 1.25 m/s, deceleration onset from 1.25 to 0.75 m/s, and deceleration return from 0.75 to 1.25 m/s. The study was approved by the Northeastern University’s internal review board (IRB #: 23-06-12).

For simulation, limb and trunk lengths were scaled to MyoFullBody, and foot orientation was calibrated using flat-foot frames. Motions were retargeted from 60 Hz recordings to MyoFullBody joint configurations at 30 Hz using GMR-Fit [20] (Figure 1a), and interpolated to the simulator’s 100 Hz control rate. Treadmill-belt velocity was estimated from foot motion during stance and reproduced on a 4 m simulated treadmill. These retargeted trajectories from Theia, consisting of full-body joint configurations and root poses, served as the reference motions for imitation learning. The resulting trajectories were divided into approximately 20 s segments of 2000 frames each. Data from all four controller conditions were pooled and split by participant into training, validation, and testing sets, ensuring that the policies were not trained on controller-specific motion data. All simulation results were evaluated on held-out testing segments.

1. *Exoskeleton Controls:* We evaluated four bilateral Exo-Boot control conditions that reflects the experimental setup on physical dephy boots collected in a laboratory (Figure 1c). The ZT condition provides a baseline for the three active-assistance controllers.
  a. *Phase-Based Controller (PBC):* The PBC controller followed the four-parameter torque pattern [5]: torque was a cubic spline of time since heel strike, normalized to the average stride time, defined by peak time, rise time, fall time and peak torque. The torque profile was defined by a peak time of 54.3% of the stride, rise time of 26.5%, fall time of 9.8%, and peak torque of 25 N·m. These spline parameters were taken from a previous human-in-the-loop optimization experiment [6]. Heel strike was detected from vertical ground reaction force (GRF), and toe-off was defined as 60% gait phase.
  b. *Machine-Learning - PBC (ML-PBC):* The ML-PBC controller uses the Gait State Estimator of [23], a multi-head convolutional neural network that estimates stance/swing state, stance phase, walking speed, and incline from shank inertial measurement unit (IMU) and ankle encoder measurements. Operating independently for each leg at 175 Hz, the controller used predicted gait events and stance phase to determine assistance timing. During stance, torque follows the same fixed phase-based profile as PBC.
  c. *Virtual Neuromuscular Controller (VNMC):* The VNMC controller, based on the reflex-driven locomotion models of [24], [25], generates ankle assistance using a virtual Hill-type plantarflexor muscle–tendon unit [26]. Operating at 150 Hz, muscle activation is regulated by delayed positive force feedback, producing load-dependent plantarflexion torque proportional to virtual muscle force and a constant ankle moment arm of 0.04 m. Unlike PBC and ML-PBC, which use predefined torque profiles, VNMC generates assistance dynamically through muscle–tendon mechanics and reflex feedback. A stride-level scaling factor, determined from the preceding stance peak, normalizes torque toward the 25 N*·*m limit without altering its reflex-generated profile.

### C. Imitation Learning

a. *Reward Design:* We trained policies for MyoFullBody wearing bilateral Dephy ExoBoots with the DeepMimic-style tracking reward [27] of MuscleMimic [20]

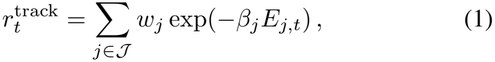

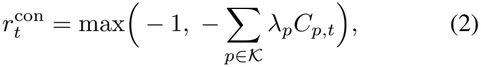

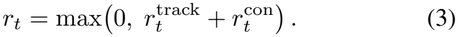

The tracking terms 𝒥 compare the simulated state with the reference frame at time *t*: root position, root linear and angular velocity, and the positions, orientations, and angular and linear velocities of 17 body sites relative to the pelvis. Vector errors are mean squared discrepancies, and orientation errors are squared geodesic angles. The penalty terms *K* are the squared action-bound violation and the mean squared muscle activation 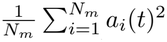, a proxy for metabolic effort. We applied an increased muscle activation penalty (*w*_*e*_ = 1.0) for all exoskeleton controllers. The policy commands muscle activations, while the scripted controller independently drives the exoskeleton.

For each exoskeleton controller, we initialized the fine-tuning of each policy from the MuscleMimic generalist checkpoint pretrained on 94.8 h of motion-capture data [20] (Figure 1b). Each policy was then fine-tuned using proximal policy optimization (PPO) [28] for 2 billion environment steps with 32,768 parallel environments across four GPUs. Episodes terminated when the pelvis position or mean pelvis-relative site position deviated from the reference by more than 1.0 m, the pelvis orientation error exceeded 1.0 rad, or the reference motion ended.

### D. Evaluation Metrics

1. *Assistance Phase Shift (APS):* To compare assistance timing across controllers with different torque profiles, we quantified changes during treadmill speed transitions using APS, defined relative to steady walking. For each stance *k*, spanning heel strike (*t*_HS,*k*_) to the end of exoskeleton torque (*t*_end,*k*_), we computed the normalized cumulative plantarflexion torque impulse:

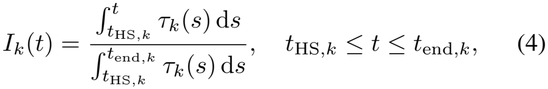

where *τ*_*k*_ is the commanded exoskeleton plantarflexion torque during stance *k*. Assistance timing was defined as the point at which 80% of the stance torque impulse had been delivered, normalized by stance duration:

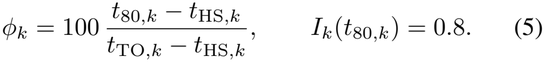

For each speed transition, APS was evaluated for the first stance of each leg beginning after the belt-speed ramp started, as 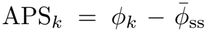, where 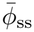is the mean assistance timing across steady-walking stances, pooled across legs and computed separately for each simulation checkpoint or experimental participant. Positive APS indicates a shift toward later assistance within stance, whereas negative APS indicates earlier assistance, enabling comparison of controller timing adaptation during non-steady walking.
2. *Kinematics, Kinetics, and Muscle Activation:* We evaluated physiological alignment during steady walking by comparing simulated joint kinematics, joint moments, and GRF with experimental measurements processed using Visual3D across the four exoskeleton conditions. We also compared simulated muscle activations across controllers to assess changes in lower-limb muscle recruitment under assistance.
3. *Muscle Metabolic Power:* Muscle metabolic power was estimated using the model of Umberger et al. [29], incorporating the lengthening-contraction formulation of [30]. For each muscle *i*, metabolic power was calculated as

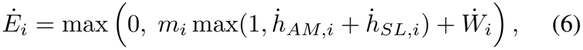

where *m*_*i*_ is muscle mass, 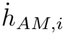 and 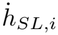 are the activation-maintenance and shortening-lengthening heat rates per unit muscle mass, and 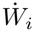 is fibre mechanical power. Muscle mass was estimated from maximum isometric force and optimal fibre length, assuming a specific tension of 0.25 MPa and a fast-twitch fibre fraction of 0.5. Fibre length, velocity, and active force were obtained from MuJoCo, which assumes rigid tendons and no pennation. Further details of the metabolic model are provided in [29], [30]. Total muscle metabolic power was calculated by summing across lower limb muscles, normalizing by the lower limb weight, and averaging over each evaluation episode:

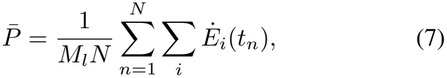

where *M*_*l*_ = 37.82 kg is the total model mass of the lower limb used in our evaluation and *N* is the number of control steps after a 3.5 s warm-up. Experimental metabolic power was estimated from oxygen consumption and carbon dioxide production using the Brockway equation [31], averaged over the last two minutes of each trial phase, and normalized by body mass. Relative changes between steady and speed-varying walking were compared across the four controllers in both simulation and experiment.

## III. Results

### A. Dephy Boot control

We first tested whether the simulation reproduces the assistance profiles of the three Dephy ExoBoot controllers. At steady speed, simulated and experimental torque profiles agreed for PBC, ML-PBC, and VNMC, with *r* = 0.99 ± 0.01 and a root-mean-square error of 1.52 ±0.43 Nm over 0 to 120% of stance (Fig. 2a). Peak torque per stance in simulation was 25.0 ± 0.03 Nm for PBC, 24.7 ± 2.1 Nm for ML-PBC, and 23.5 ± 2.3 Nm for VNMC, against 24.9 ±1.1, 25.0 ±1.4, and 24.2 ±1.5 Nm in the experiment.

**Fig. 2.**
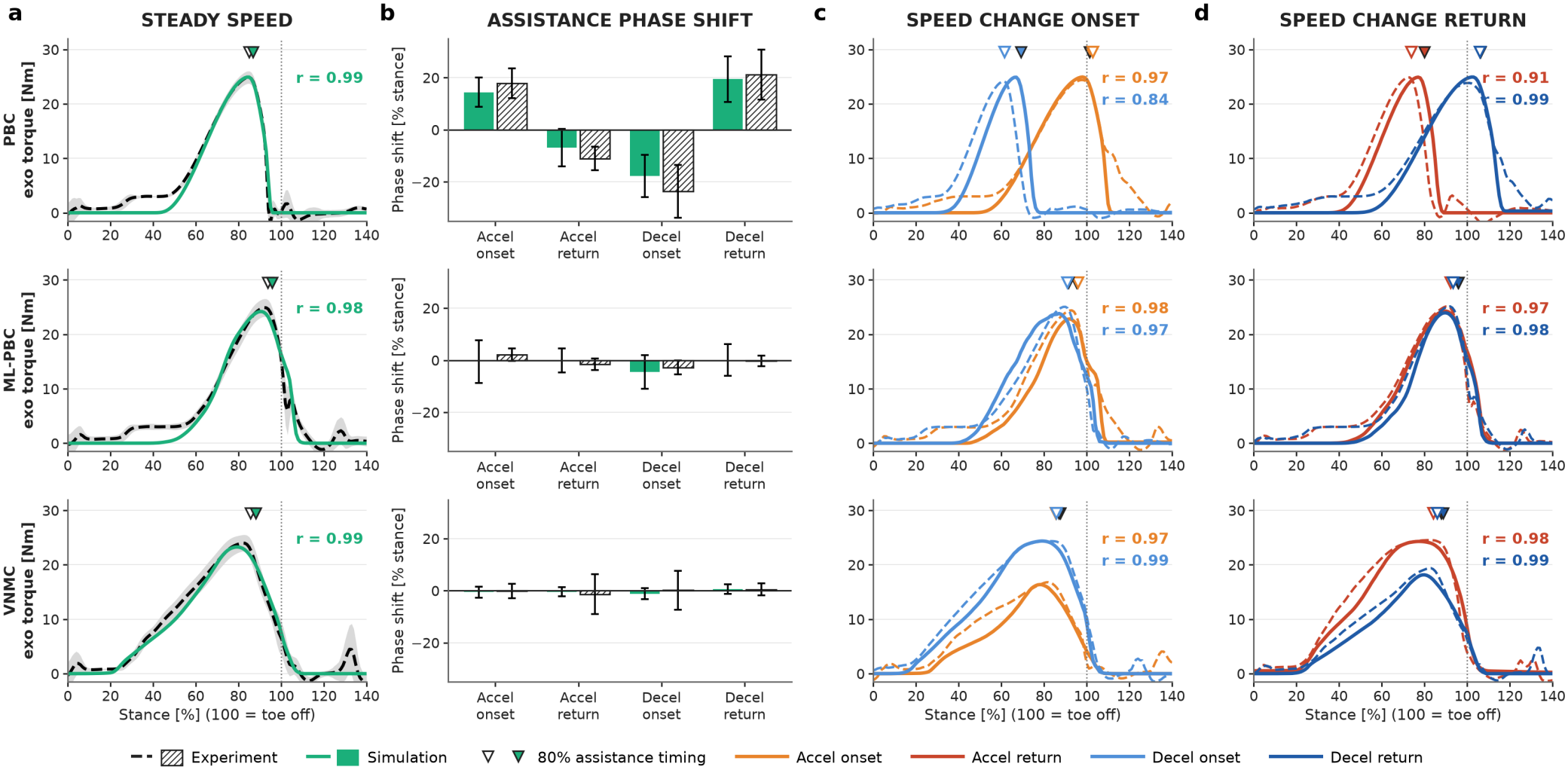
Exoskeleton assistance during steady and speed-varying treadmill walking. **a**, Dephy exoskeleton plantarflexion torque during steady walking at 1.25 m/s, comparing simulated and experimental profiles (mean ± SD). **b**, Assistance phase shift (APS) during speed transitions, defined as the change in 80% torque-impulse timing relative to steady walking (mean ± SD). **c**, Torque profiles at acceleration and deceleration onset. **d**, Torque profiles upon return to steady speed, with colors indicating transition conditions. Pearson correlation (*r*) measures agreement between mean torque profiles over 0–120% stance. Simulations are evaluated against experimental data from held-out participants.

During speed transitions, the controllers showed distinct APS responses (Fig. 2b). Experimentally, PBC assistance was delayed at acceleration onset (17.9± 5.7%) and deceleration return (21.1 ±9.6%), but advanced at acceleration return (*−*11.0 ±4.5%) and deceleration onset (*−*23.6± 10.2%). In contrast, ML-PBC and VNMC maintained near-zero APS across all transitions. The simulation reproduced these controller-specific patterns, capturing the direction and magnitude of PBC timing shifts while preserving the near-zero APS of ML-PBC and VNMC. The mean absolute differences between simulated and experimental APS were 3.8 ± 1.7%, 1.5 ±1.0%, and 0.7 ±0.5% of stance for PBC, ML-PBC, and VNMC, respectively. Across speed transitions, simulated and experimental torque profiles showed strong agreement (*r* = 0.96 ± 0.05).

### B. Physiological Alignment

We next evaluated whether the simulated policies reproduced experimental gait kinematics and kinetics during steady walking. Across four controllers, the simulation captured the overall profiles of hip, knee, and ankle joint angles, as well as the corresponding joint moments and GRF (Fig. 3a–c). Knee angle matched the experiment with *r* = 0.98 (SD below 0.01) and a root-mean-square error of 3.9±0.2^*°*^, and ankle angle with *r* = 0.87±0.02 and an error of 3.5 ±0.4^*°*^. The largest kinematic differences occurred in hip flexion and trunk motion, with hip flexion followed the experimental profile (*r* = 0.99) but with a constant offset of 17.4 ±0.5^*°*^.

**Fig. 3.**
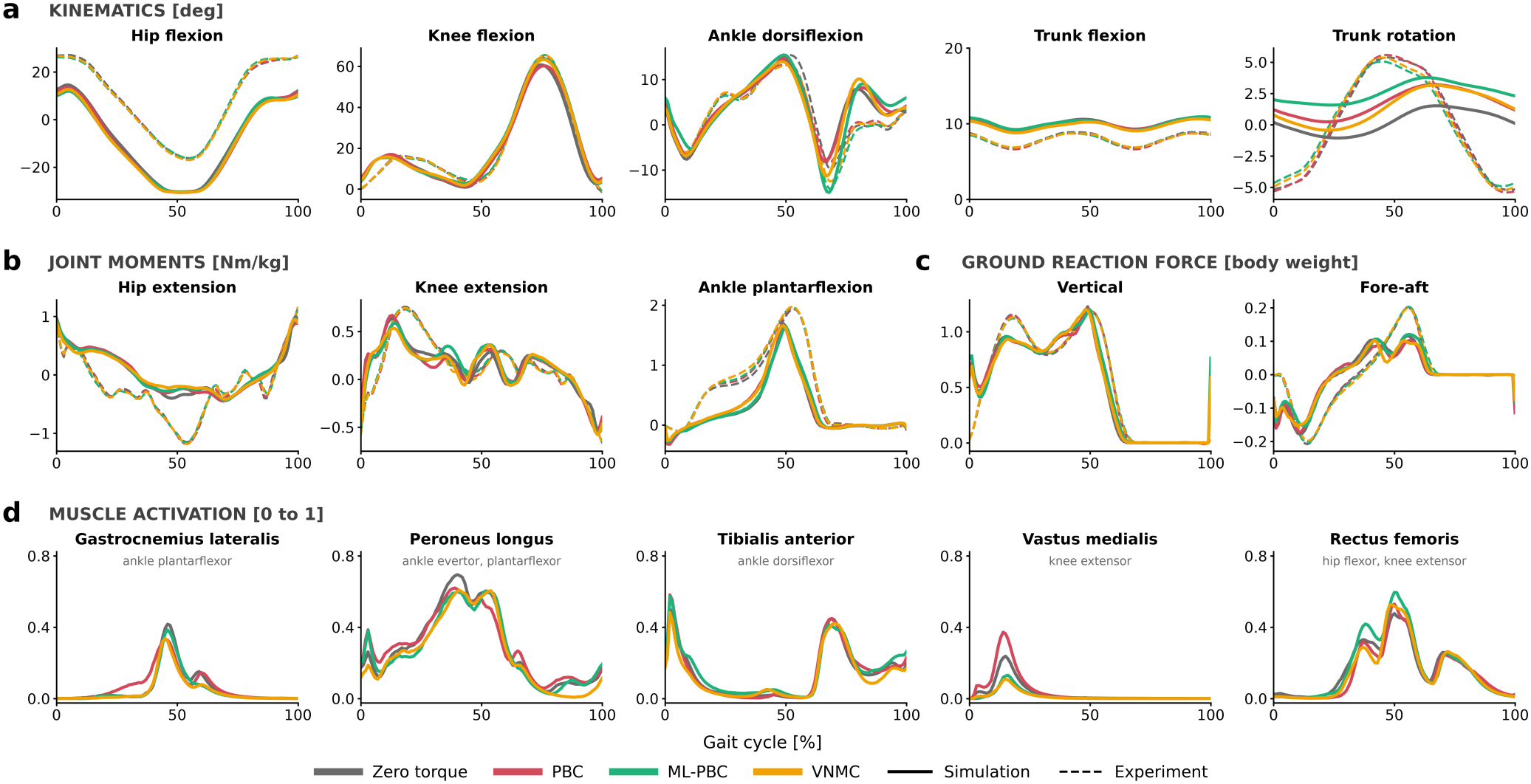
Comparison of simulated and experimental gait during steady treadmill walking. Simulated policies were fine-tuned under zero-torque (ZT), PBC, ML-PBC, and VNMC conditions and evaluated at 1.25 m/s on held-out participants. Solid lines show simulation averaged across right-leg strides, while dashed lines show experimental means across 11 participants. Gait cycles are normalized between consecutive ipsilateral heel strikes. **a**, Joint kinematics **b**, Net joint moments, including exoskeleton torque at the ankle. **c**, Ground reaction forces normalized by body weight. **d**, Simulated muscle activations; experimental EMG is not shown as it was not collected.

Joint moments and ground reaction forces, which are absent from both the observations and reward function during imitation learning, emerged naturally and shows good agreement with experimental measurements. Joint moment correlations ranged from *r* = 0.79 to 0.92, with the highest agreement at the ankle plantarflexion moment, although peak moments were consistently underestimated by 15–20%. Vertical ground reaction forces were well reproduced (*r* = 0.94), with similar peak magnitudes (1.208 vs. 1.179 BW).

We further compared muscle activation patterns across the four assistance conditions (Fig. 3d). Exoskeleton assistance reduced activation in the gastrocnemius lateralis, a primary ankle plantarflexor, particularly during push-off. However, this reduction was not observed uniformly across other lower-limb muscles. The peroneus longus, which contributes to ankle stabilization and plantarflexion, showed relatively small changes, while the tibialis anterior, responsible for ankle dorsiflexion, maintained similar activation profiles across controllers. In the thigh, the vastus medialis and rectus femoris exhibited controller-dependent differences, with no consistent reduction under assistance.

### C. Metabolic cost

We next investigated how different exoskeleton controllers affect muscle metabolic cost during steady and speed-varying walking. At steady speed, simulated metabolic power was lower under all three assistance controllers than under ZT (Fig. 4a). During speed transitions, metabolic power increased slightly across all four conditions. The simulation reproduced the trend of a larger increase under PBC (1.61%) than under ML-PBC (1.38%), VNMC (1.47%), and ZT (1.37%), although these differences were substantially smaller than those observed experimentally (Fig. 4b).

**Fig. 4.**
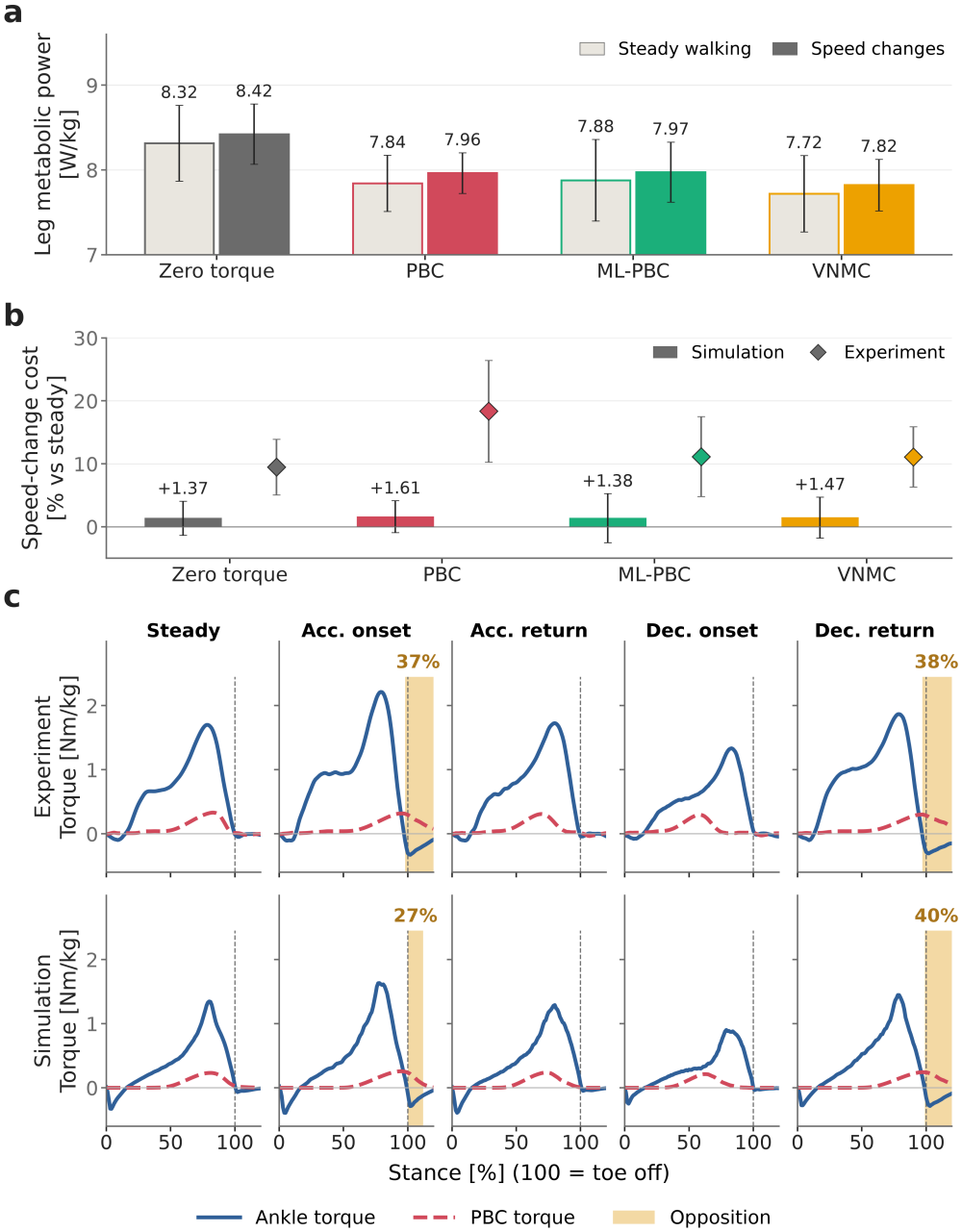
Metabolic cost and ankle torque coordination during steady and speed-varying treadmill walking. **a**, Simulated metabolic power of lower limb during steady walking and speed transitions, estimated using the Umberger model [30]. **b**, Relative change in metabolic cost during speed transitions, comparing simulation with experimental. **c**, Biological ankle and PBC exoskeleton torques during steady walking and the first stance after each speed transition. Shading indicates opposing torque directions, with percentages showing the proportion of the assistance period in opposition. Simulation results are averaged across strides, with experimental ankle torque calculated by subtracting exo-torque from the net ankle moment.

To examine this discrepancy, we compared the biological ankle moment and exoskeleton torque during steady walking and speed transitions under PBC (Fig. 4c). Opposition was defined as the portion of the assistance period during which plantarflexion assistance coincided with a dorsiflexion-directed biological ankle moment. The simulation reproduced the experimentally observed opposition during acceleration onset and deceleration return, when PBC torque extended beyond toe-off into early swing. Opposition accounted for 27% and 40% of the assistance period in simulation, compared with 37% and 38% experimentally, respectively. In contrast, no opposition occurred during steady walking or the two transitions with advanced assistance, where torque ended before toe-off in both simulation and experiment.

### D. Reference-Dependent Gait Kinematics

We examined whether the simulation could independently reproduce controller-specific ankle responses beyond the given reference motion by applying each controller while tracking either its corresponding assisted recording or a ZT recording (Fig. 5). Simulated ankle kinematics closely followed the tracked reference regardless of assistance, with mean absolute differences of 1.6–2.7^*°*^ across controllers and reference conditions. For example, PBC simulation reached 18.4^*°*^ after deceleration return when tracking the assisted recording, but only 11.0^*°*^ when tracking the ZT recording, despite identical assistance.

**Fig. 5.**
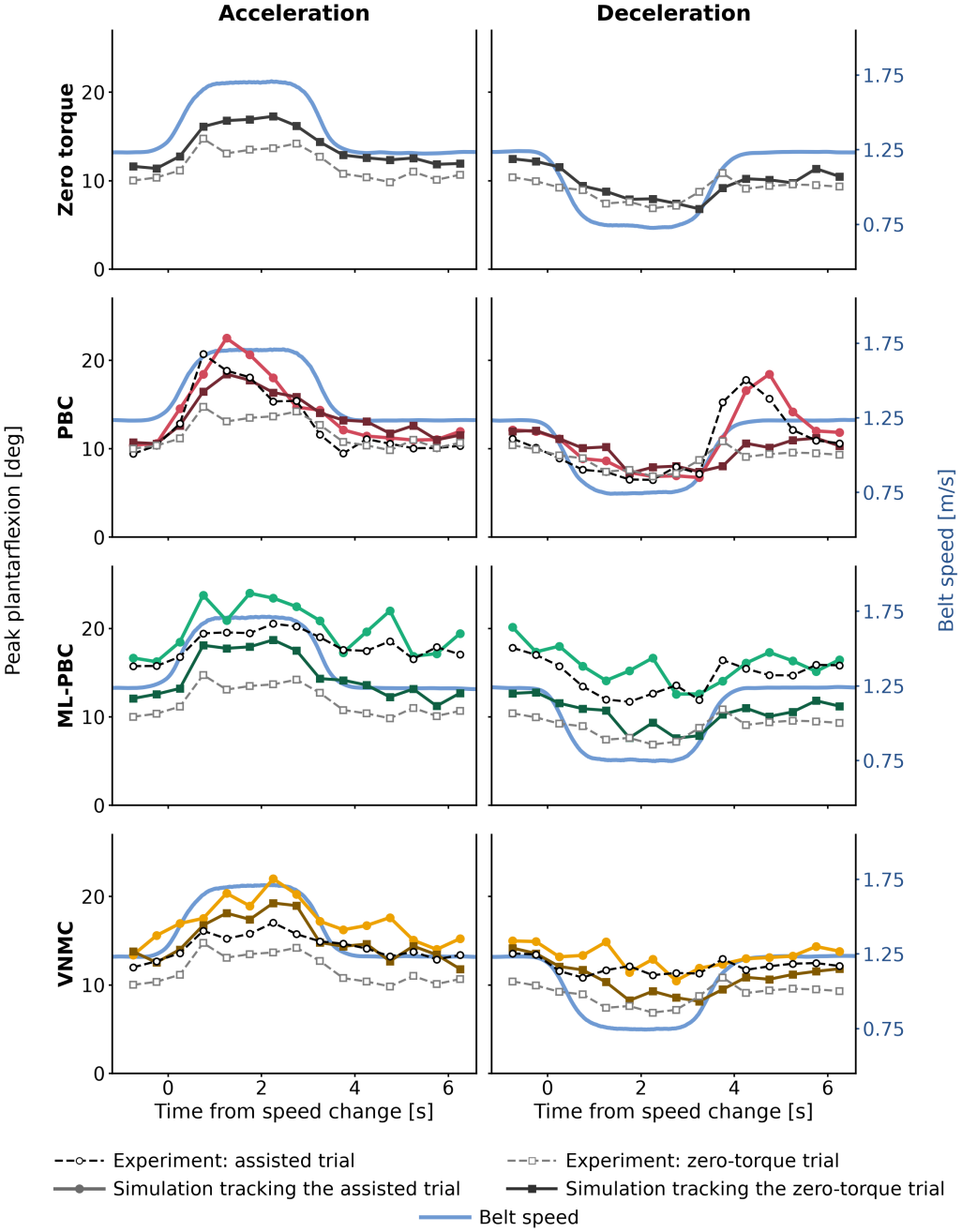
Reference-dependent ankle kinematics during treadmill speed transitions. Rows correspond to the three assisted controllers (PBC, ML-PBC, VNMC), and columns show acceleration and deceleration. Time zero marks the onset of the speed change. Each point represents the mean peak ankle plantarflexion angle within a 0.5 s window across held out test segments. The same exoskeleton controller is applied in both simulations rollouts, with only the tracked reference motion differing. Simulated ankle kinematics followed the tracked reference motion rather than independently adapting to the applied exoskeleton assistance.

To isolate the effect of exoskeleton torque from differences in reference motion, we compared assisted and ZT simulations tracking identical ZT recordings. Assistance changed peak plantarflexion by only 0.2 ± 1.4^*°*^ for PBC, 0.7 ±1.1^*°*^ for ML-PBC, and 1.2±1.2^*°*^ for VNMC, substantially smaller than the experimentally observed differences.

## IV. Discussion

To answer the question posed in the Introduction: To what extent can MuscleMimic predict human–exoskeleton interactions, both in terms of exoskeleton control behavior and physiological responses? Our results demonstrate strong agreement at the exoskeleton controller level. The simulation reproduces the distinct assistance timing responses of PBC, ML-PBC, and VNMC during speed transitions, suggesting that the interaction between device control, sensor feedback, and walking dynamics is well captured. Previous simulation-based studies have primarily focused on optimizing exoskeleton assistance or demonstrating successful controller deployment. Our work extends these efforts by directly validating whether different controllers reproduce their experimentally observed behavior under changing walking conditions. This provides a basis for testing and comparing exoskeleton control strategies in simulation before evaluating them on human participants in future studies.

At the physiological level, the simulation demonstrated good agreement with experimental gait kinematics and kinetics, including joint trajectories, moments, and ground reaction forces. Notably, joint moments and ground reaction forces were absent from the imitation objective, suggesting that the simulation captures walking mechanics beyond prescribed kinematics. Beyond reproducing gait mechanics, the simulation also captured the experimentally observed interaction between exoskeleton assistance and biological ankle moment, including periods of opposing torque during speed transitions. These findings allow our simulation framework to assess how effectively exoskeleton assistance offloads biological joints across walking conditions, beyond the magnitude and timing of delivered torque.

At the muscle level, exoskeleton assistance reduced activation in selected ankle plantarflexors, but these reductions were not consistent across other lower-limb muscles. This may partly reflect muscle redundancy, as multiple recruitment patterns can produce similar joint motions and torques, making muscle activation difficult to infer from kinematics alone. Discrepancies in predicted metabolic cost may further arise from simplified muscle dynamics and metabolic models, which may not fully capture muscle co-contraction, fatigue, and individual differences in muscle recruitment and energetics. These findings encourage further validation against experimental EMG and metabolic measurements, alongside improvements in muscle and metabolic modeling. Despite these agreements, the current framework relies on imitation learning with pre-collected reference motions rather than predictive control driven by higher-level objectives. Consequently, the policy prioritizes tracking prescribed kinematics over independently adapting to exoskeleton assistance (Fig. 5). These observations indicate that *simulated ankle responses are primarily inherited from the reference motion rather than emerging from exoskeleton assistance*, as the policy compensates for the applied torque. Thus, while the platform can reproduce experimentally observed biomechanical interactions under prescribed motions, its ability to predict spontaneous gait adaptations to different exoskeleton control strategies remains limited. This motivates the development of predictive control driven by higher-level objectives, such as maintaining walking stability and minimizing metabolic effort, to enable gait adaptations to emerge from human–exoskeleton interactions.

## V. Conclusion

This work demonstrates the potential of full-body musculoskeletal simulation for evaluating exoskeleton controllers under dynamic walking conditions. The simulation reproduces controller-specific assistance and key biomechanical responses, including interactions between exoskeleton torque and biological joint moments. However, discrepancies in metabolic cost and the dependence of gait adaptations on reference motions suggest that imitation learning alone is insufficient to predict physiological responses to exoskeleton assistance. These findings provide a basis for improving neuromuscular models and developing more reliable simulation-based approaches to exoskeleton design and rehabilitation.

